# Higher Life’s Essential 8 score is associated with reduced risk of dysglycemia and all-cause mortality among patients with chronic steatotic liver disease

**DOI:** 10.64898/2026.12.08.772440

**Authors:** Lingqiong Jiang, Junjie Xie, Xinyuan Wang, Qianyun Wu, Wenwen Wang, Wentao Wang, Lingxiao Zhang, Wanshui Yang, Jing Ni

## Abstract

**Background:** Metabolic dysfunction-associated steatotic liver disease (MASLD) and alcohol-associated fatty liver disease (AFLD) are the two major subtypes of steatotic liver disease (SLD), both closely associated with dysglycemia. However, the prognostic value of cardiovascular health (CVH) measured by the Life’s Essential 8 (LE8) score across different SLD subtypes remains unclear. This study aimed to evaluate the associations of CVH and dysglycemia with MASLD and AFLD, and compare subtype-specific patterns.

**Method:** This study included 780 Chinese adults with SLD from the Anhui Liver Disease Study (ALDS) and 4,004 US adults with SLD from NHANES. Multivariable-adjusted Logistic regression, restricted cubic spline (RCS) and subgroup analyses were used to explore the associations between CVH and dysglycemia. Cox proportional hazards models were adopted to assess the link between CVH and all-cause mortality.

**Results:** Higher LE8 scores were significantly associated with lower odds of dysglycemia in the overall SLD population in both cohorts. This inverse association remained robust in MASLD but was attenuated in AFLD, particularly in ALDS. Health factor scores showed consistent inverse associations with dysglycemia, while health behavior scores were mostly nonsignificant. RCS revealed an inverse dose–response relationship between LE8 and dysglycemia. In NHANES, higher LE8 scores predicted lower all-cause mortality in MASLD but higher mortality in AFLD.

**Conclusion:** The LE8 score is inversely associated with dysglycemia in SLD, primarily driven by health factor metrics. Incorporating the LE8 score into risk assessment may improve risk stratification and facilitate early identification of high-risk individuals with SLD.

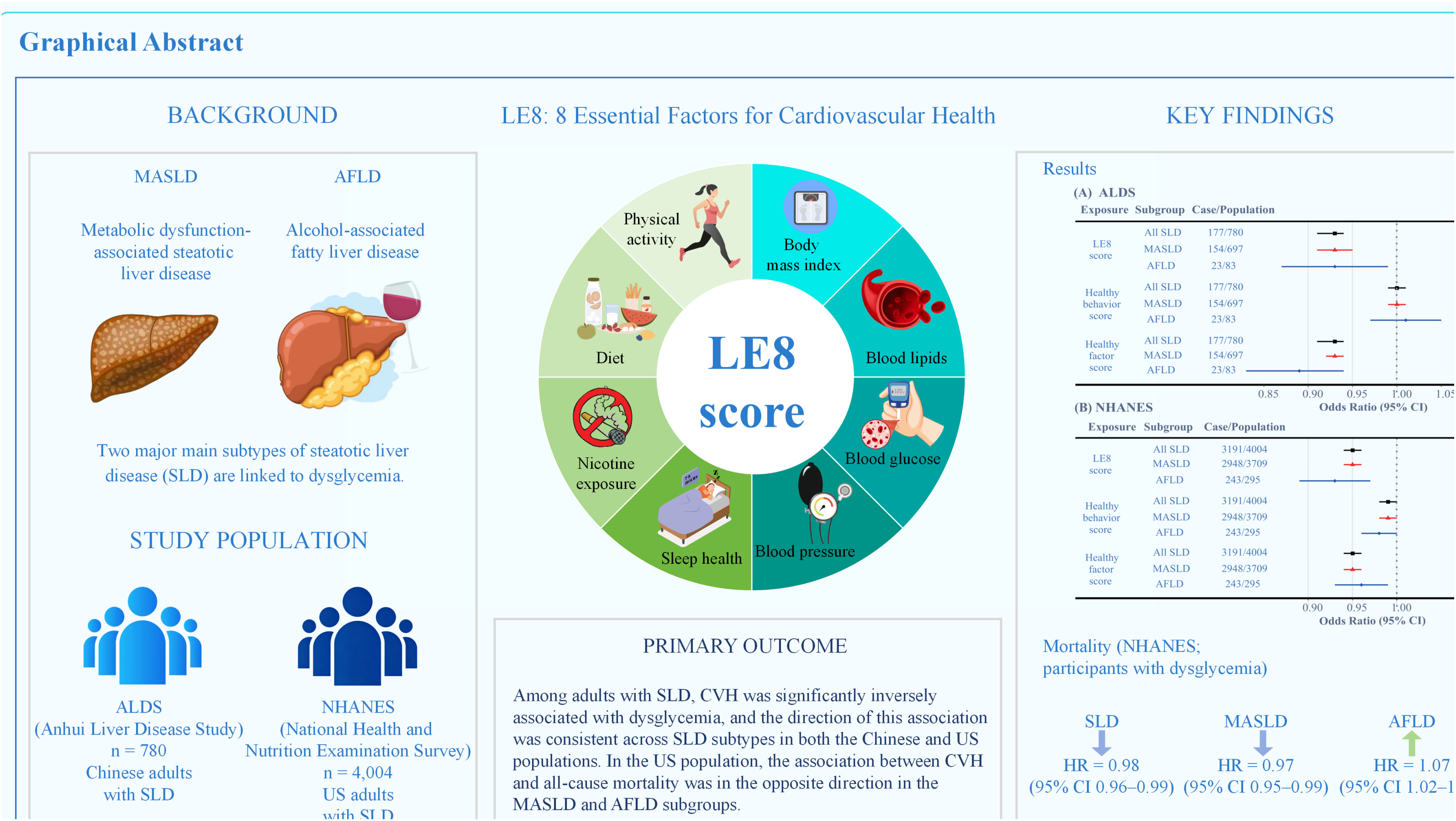

## Background

Steatotic liver disease (SLD), which includes metabolic dysfunction-associated steatotic liver disease (MASLD) and alcohol-associated fatty liver disease (AFLD), represents the most prevalent spectrum of chronic liver diseases worldwide. ^1^With the ongoing global epidemics of obesity and metabolic syndrome, the burden of SLD continues to escalate. ^2^Current estimates indicate that approximately 1.7 billion individuals are affected globally, and modeling projections suggest that the prevalence may exceed 55% of adults by 2040. This growing burden has positioned SLD as a major public health challenge worldwide.^3^

Prediabetes and diabetes (collectively referred to as “dysglycemia”) are among the most common comorbidities in patients with SLD, creating a complex clinical situation of “diabetes and liver co-morbidity”.^4,5^ Studies have shown that there is a bidirectional promoting relationship between SLD and abnormal blood sugar: on the one hand, insulin resistance and glycolipid metabolism disorders are the core mechanisms of SLD; on the other hand, liver steatosis can further aggravate insulin resistance and accelerate the progression of diabetes. This vicious cycle significantly increases the risk of cardiovascular diseases, liver cirrhosis, and hepatocellular carcinoma, imposing a heavy burden on patients’ prognosis and medical resources.^6–8^

Cardiovascular Health (CVH) is an important indicator reflecting the comprehensive control level of individual cardiovascular risk factors. In 2022, the American Heart Association (AHA) expanded the original “Life’s Simple 7” framework by adding a sleep health indicator and launched the “Life’s Essential 8” (LE8) assessment framework.^9^ LE8 covers four health behaviors (diet, physical activity, nicotine exposure, sleep health) and four health factors (BMI, blood glucose, blood pressure, and non-HDL cholesterol), providing a more comprehensive tool for the comprehensive assessment and promotion of cardiovascular health.^10,11^ The higher the CVH score, the better the cardiovascular health status, and the lower the long-term cardiovascular events and mortality risk. In recent years, the relationship between CVH and SLD has received extensive attention.^12–16^ However, in the special population of SLD, the association between CVH and abnormal blood sugar levels has not been fully elucidated. In particular, although MASLD and AFLD belong to SLD, there are significant differences in etiology, pathophysiological mechanisms, and clinical characteristics: MASLD is driven mainly by metabolic disorders, while AFLD is mainly caused by alcohol exposure.^9,11,17^

Therefore, clarifying these subtype-specific differences is of great clinical and public health significance for formulating individualized prevention and management strategies for liver-glycemic comorbidities. This study aims to explore the relationship between cardiovascular health and diabetes-related metabolic disorders in patients with MASLD and AFLD, using data from the Anhui Liver Disease Study (ALDS) and the National Health and Nutrition Examination Survey (NHANES), and to compare the different patterns of this relationship between these two subtypes of chronic liver diseases.

## Methods

### Study population

#### The Anhui Liver Disease Study

The Anhui Liver Diseases Study (ALDS) is an ongoing prospective cohort study initiated in 2020, recruiting approximately 6,200 community-dwelling adults aged 18 years or older from Lu’an and Ma’anshan cities in Anhui Province, Central-Eastern China. Details of the ALDS design were described previously.^18–20^ In this cross-sectional analysis, we used data from the first follow-up visit of the ALDS cohort. Only participants from the Lu’an site were included because detailed dietary and lifestyle surveys were conducted exclusively at this site. A total of 780 participants were included in the final analysis (Figure. 1). All participants provided written informed consent before enrollment. The study protocol was approved by the Ethics Committee of Anhui Medical University (approval nos. 20200897 and 20210730).

**Figure 1.**
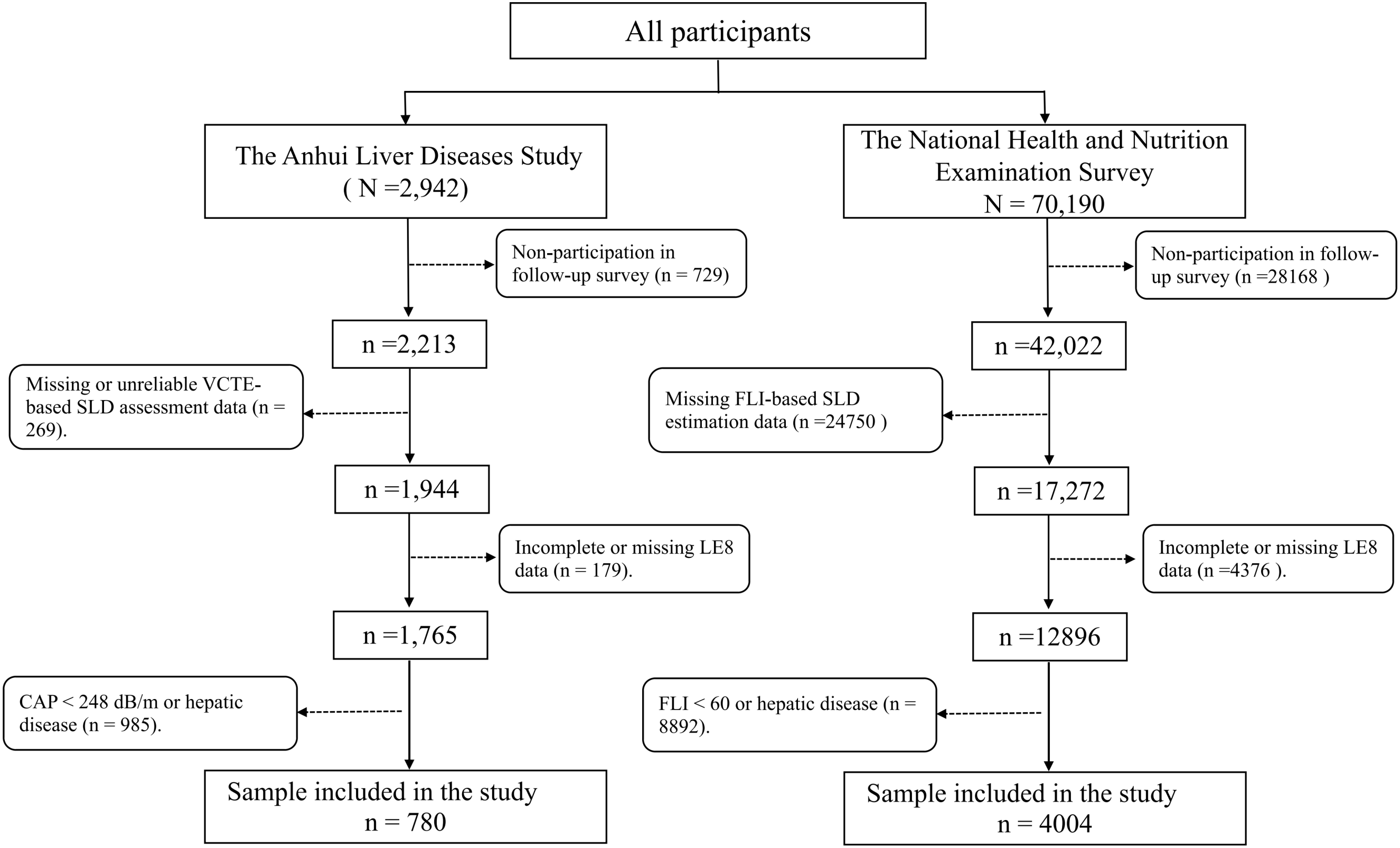
Flowchart of participants selection. **Abbreviations:** SLD, steatotic liver disease; LE8, life’s essential 8; VCTE, vibration-controlled transient elastography; CAP, controlled attenuation parameter; FLI, fatty liver index.

### The National Health and Nutrition Examination Survey (NHANES)

This study included participants from the seven cycles of NHANES conducted from 2005 to 2018 (https://www.cdc.gov/nchs/nhanes/about/erb.html.). For the mortality analysis, eligible participants were linked to the NHANES Public-Use Linked Mortality Files through December 31, 2019; these files provide cause-specific and all-cause mortality outcomes based on probabilistic linkage to National Center for Health Statistics (NCHS) mortality records and the National Death Index (NDI).^16^ Eventually, a total of 4,004 participants who met the criteria were included in the analysis (**Figure. 1**).

### Definitions of LE8 and LE4 Scores

LE8 was constructed using the American Heart Association’s 2022 updated definition of CVH.^9^ The LE8 comprises eight components: four health behaviors (diet, physical activity, nicotine exposure, sleep health) and four health factors (BMI, blood glucose, blood pressure, and non-HDL cholesterol). Each component is scaled from 0 to 100, and the LE8 score is calculated as the unweighted average of all eight component scores. The total score ranges from 0 to 100, where higher values reflect better CVH. The LE4 scores are the unweighted average values of the four components of healthy behaviors and the four components of healthy factors (Specific scoring criteria were provided in Supplementary material online, Table 1 - 3).^9,17^

### Definitions of SLD, MASLD and ALD

In the ALDS study, hepatic steatosis was evaluated using the controlled attenuation parameter (CAP) obtained via VCTE. The measurement was conducted by a certified operator using the FibroScan® 502 Touch (France, Paris, Echosens). All participants were required to fast for at least four hours before the measurement. Each participant underwent at least 10 valid measurements, and the median CAP was automatically calculated by the equipment. Hepatic steatosis was defined as CAP ≥ 248 dB/m.^21–23^ In the NHANES study, hepatic steatosis was determined using the fatty liver index (FLI). FLI is calculated based on BMI, waist circumference, triglycerides (TG), and γ-glutamyl transtableFferase (GGT). FLI ≥ 60 was defined as having a higher probability of hepatic steatosis.^21,23,24^

MASLD required SLD, at least one cardiometabolic risk factor (CMRF), and mean daily alcohol intake ≤ 20g in women or ≤ 30g in men (Supplementary material online, Table 4)^25^. Mean daily ethanol intake was estimated from drinking frequency and usual quantity per drinking day during the preceding 12 months, assuming 14 g of ethanol per standard drink.^26^ MetALD was defined as SLD with at least one CMRF and ethanol intake of 20–50 g/day in women or 30–60 g/day in men.^27^ Intake > 50 g/day in women or > 60 g/day in men was classified as ALD.^28^ Owing to the limited numbers and unstable separate estimates, MetALD and ALD were combined into the study-specific AFLD group (Supplementary material online, Table 5).^7,29^

### Definitions of dysglycemia

The primary outcome was dysglycemia, encompassing prediabetes and diabetes. Ascertainment followed the 2021 American Diabetes Association criteria and the approach used in the referenced NHANES investigation.^30^ Diabetes was defined by any of the following: self-reported physician diagnosis; current insulin injection or oral glucose-lowering medication; HbA1c ≥ 6.5%; fasting plasma glucose ≥ 7.0 mmol/L; or 2-hour plasma glucose ≥ 11.1 mmol/L during an oral glucose tolerance test.^31,32^ Among individuals who did not meet any diabetes criterion, prediabetes was identified by HbA1c 5.7%–6.4%, fasting plasma glucose 5.6–6.9 mmol/L, or 2-hour plasma glucose 7.8–11.0 mmol/L.^33,34^ A participant was considered to have dysglycemia if either prediabetes or diabetes was present.^30,31,33,35^

### Assessment of covariates

The covariates included age, gender, educational level (high school or less, college or associate’s degree, and college graduate or above), marital status (married and unmarried), and poverty income ratio (PIR). In the NHANES study, additional covariates related to ethnicity (Mexican Americans, other Hispanics, non-Hispanic whites, non-Hispanic blacks, and other races) were included.

### Statistical analysis

In the baseline table, continuous variables are expressed as weighted median (interquartile range), while categorical variables are expressed as weighted proportions. The main analysis employs a multivariable-adjusted logistic regression model to estimate the odds ratio (OR) and 95% confidence interval (CI) of the total LE8 score, health behavior score, and health factor score with dysglycemia in the SLD, MASLD, and AFLD populations. The restricted cubic spline (RCS) model is used to assess the dose-response relationship between LE8, health behavior score, and health factor score and dysglycemia. In NHANES, using death linkage data, the Cox proportional hazards model is used to estimate the hazard ratios (HR) and 95% CI of LE8, health behavior score, and health factor score with all-cause mortality.

To further explore the main findings, subgroup analysis was conducted, stratified by age (<50 years vs. ≥50 years) and gender. At the same time, sensitivity analysis was performed to assess the robustness of the results. Firstly, participants diagnosed with pre-diabetes were excluded. Secondly, the LE7 (excluding blood glucose variables) was used as the main variable for analysis.

All analyses were performed using R software version 4.2.3, and a 2-tailed *P* < 0.05 was considered statistically significant.

## Results

### Baseline characteristics of the study population

A total of 780 adults with SLD from the ALDS (697 with MASLD and 83 with AFLD) and 4,004 adults with SLD from the NHANES (3,709 with MASLD and 295 with AFLD) were included in the final analysis. Baseline characteristics are summarized in Table 1. In the ALDS study, participants in the AFLD group were younger, more often male, and had a higher median LE8 score than those in the MASLD group. As expected from the study-specific classification, alcohol intake was substantially higher in AFLD. In the NHANES study, AFLD participants were more often male and reported higher median alcohol intake than MASLD participants; dysglycemia prevalence was numerically lower but did not differ significantly. Median LE8 scores were similar between groups. The distribution of CMRFs differed by SLD subtype in ALDS but not in NHANES.

**Table 1.** Baseline Characteristics of participants at baseline in the ALDS and NHANES studies.

| **Characteristic** | **Category** | **ALDS (N = 780)<br>SLD subtype** |  |  | **NHANES (N = 4004)<br>SLD subtype** |  |  |
|  |  | **MASLD<br>(n = 697)** | **AFLD<br>(n = 83)** | ***P*_value** | **MASLD<br>(n = 3709)** | **AFLD<br>(n = 295)** | ***P*_value** |
|---|---|---|---|---|---|---|---|
| **Age, years; Median (Q1, Q3)** |  | 63.0 (54.5, 70.0) | 58.0 (50.0, 68.0) | 0.003 | 50.0 (37.0, 61.0) | 47.0 (37.0, 59.0) | 0.263 |
| **Gender, n (%)** |  |  |  | <0.001 |  |  | <0.001 |
|  | Male | 239 (34.3) | 65 (78.3) |  | 1945 (53.6) | 213 (73.0) |  |
|  | Female | 458 (65.7) | 18 (21.7) |  | 1764 (46.4) | 82 (27.0) |  |
| **Education, n(%)** |  |  |  | 0.175 |  |  | 0.361 |
|  | <9 years | 437 (62.7) | 49 (59.0) |  | 321 (4.9) | 21 (3.8) |  |
|  | 9-12 years | 152 (21.8) | 25 (30.1) |  | 1389 (34.8) | 140 (40.1) |  |
|  | >12years | 108 (15.5) | 9 (10.8) |  | 1999 (60.3) | 134 (56.2) |  |
| **Marital status, n(%)** |  |  |  | 0.890 |  |  | 0.035 |
|  | Living alone | 84 (12.1) | 11 (13.3) |  | 820(18.3) | 79 (26.0) |  |
|  | Living with partners | 613 (87.9) | 72 (86.7) |  | 2889 (81.7) | 216 (74.0) |  |
| **PIR, n (%)** |  |  |  | 0.075 |  |  | 0.373 |
|  | Low PIR | 297 (42.6) | 45 (54.2) |  | 1082 (20.8) | 99 (25.9) |  |
|  | Mediate PIR | 208 (29.8) | 16 (19.3) |  | 1467 (36.1) | 110 (34.7) |  |
|  | High PIR | 192 (27.5) | 22 (26.5) |  | 1160 (43.0) | 86 (39.4) |  |
| **Ethnicity, n (%)** |  |  |  | / |  |  | 0.220 |
|  | Chinese | 697 (100) | 83 (100) |  | / | / |  |
|  | Mexican American | / | / |  | 638 (9.4) | 55 (8.8) |  |
|  | Other Hispanic | / | / |  | 362 (5.6) | 17 (3.7) |  |
|  | Non-Hispanic White | / | / |  | 1728 (69.6) | 158 (75.9) |  |
|  | Non-Hispanic Black | / | / |  | 753 (10.3) | 56 (8.7) |  |
|  | Other races | / | / |  | 228(5.1) | 9 (2.8) |  |
| **dysglycemia, n (%)** |  | 154 (22.1) | 23 (27.7) | 0.310 | 2948 (76.3) | 243 (74.7) | 0.746 |
| **LE8; Median (Q1, Q3)** |  | 68.1 (59.1, 75.6) | 72.5 (65.0, 80.6) | <0.001 | 60.0 (52.0, 67.9) | 58.8 (51.9, 66.80 | 0.259 |
| **CMRF, n (%)** |  |  |  | 0.004 |  |  | 0.630 |
|  | 0 | 0 ( 0.0) | 1 ( 1.2) |  | 0 (0.0) | 0 (0.0) |  |
|  | 1 | 75 (10.8) | 8 ( 9.6) |  | 231 (7.9) | 15 (10.8) |  |
|  | 2 | 190 (27.3) | 31 (37.3) |  | 643 (17.6) | 56 (18.8) |  |
|  | 3 | 216 (31.0) | 21 (25.3) |  | 1004 (25.4) | 95 (27.6) |  |
|  | 4 | 155 (22.2) | 21 (25.3) |  | 864 (23.7) | 72 (21.1) |  |
|  | 5 | 61 ( 8.8) | 1 ( 1.2) |  | 967 (25.5) | 57 (21.7) |  |
| **Alcohol use, g/day; Median (Q1, Q3),** |  | 0.0 (0.0, 0.1) | 52.0 (38.0, 76.1) | <0.001 | 0.9 (0.0, 4.7) | 42.0 (32.0, 56.0) | <0.001 |

**Abbreviations:** ALDS, Anhui Liver Disease Study; NHANES, National Health and Nutrition Examination Survey; SLD, steatotic liver disease; MASLD, metabolic dysfunction–associated steatotic liver disease; AFLD, alcoholic fatty liver disease; Q1, first quartile; Q3, third quartile; PIR, poverty income ratio; LE8, life’s essential 8; CMRF, cardiometabolic risk factor.

### Association of cardiovascular health with dysglycemia in SLD subtypes

A multivariate-adjusted logistic regression model was constructed to explore the independent association between cardiovascular health indicators and the risk of dysglycemia (Figure. 2). In the ALDS study, stratified analysis by SLD subtype showed that the higher the LE8 score, the lower the risk of dysglycemia, and this was significantly correlated in all groups (SLD: OR = 0.93, 95% CI 0.91-0.94, *P* < 0.001; MASLD: OR = 0.93, 95% CI 0.91-0.95, *P* < 0.001; AFLD: OR = 0.93, 95% CI 0.87-0.99, *P* = 0.022). For the health factor score, it also showed a significant negative correlation with dysglycemia in the overall SLD population and each subgroup (SLD: OR = 0.93, 95% CI 0.91-0.94, *P* < 0.001; MASLD: OR = 0.93, 95% CI 0.92-0.94, *P* < 0.001; AFLD: OR = 0.89, 95% CI 0.83-.94, *P* < 0.001). In contrast, within the SLD population and each subgroup, health behavior scores were not statistically significant (all *P* > 0.05). In the NHANES study, the higher the LE8 score, the lower the risk of dysglycemia, and this was significantly correlated in all groups (SLD: OR = 0.95, 95% CI 0.94-0.96, *P* < 0.001; MASLD: OR = 0.95, 95% CI 0.94-0.96, *P* < 0.001; AFLD: OR = 0.93, 95% CI 0.89-0.97, *P* = 0.022). For the health factor score, it also showed a significant negative correlation with dysglycemia (SLD: OR = 0.95, 95% CI 0.94-0.96, *P* < 0.001; MASLD: OR = 0.95, 95% CI 0.94-0.96, *P* < 0.001; AFLD: OR = 0.96, 95% CI 0.93-0.99, *P* = 0.008). However, health behavior scores were negatively correlated with dysglycemia in the SLD and MASLD populations (SLD: OR = 0.99, 95% CI 0.98–1.00, *P* = 0.017; MASLD: OR = 0.99, 95% CI 0.98-1.00, *P* = 0.023), but not statistically significant in AFLD.

**Figure 2.**
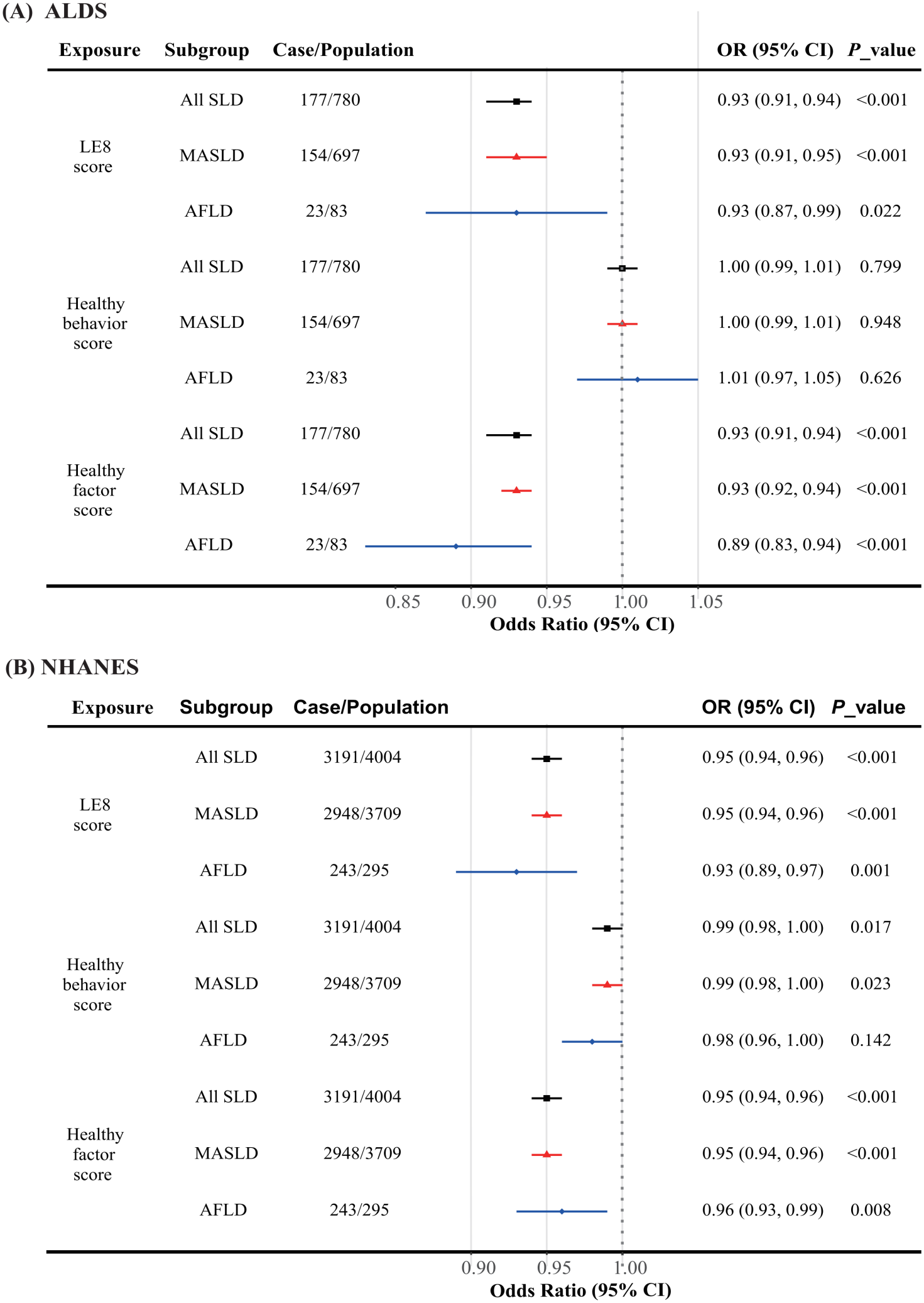
Association between cardiovascular health and dysglycemia across SLD groups in the ALDS and NHANES studies. **Abbreviations:** ALDS, Anhui Liver Disease Study; NHANES, National Health and Nutrition Examination Survey; SLD, steatotic liver disease; MASLD, metabolic dysfunction–associated steatotic liver disease; AFLD, alcoholic fatty liver disease; LE8, life’s essential 8; OR, odds ratio; 95% CI, 95% confidence interval. The ALDS has adjusted for age, gender, PIR, education level, and marital status; the NHANES has adjusted for age, gender, ethnicity, PIR, education level, and marital status.

### Dose-response relationship between cardiovascular health and dysglycemia

In addition to our primary analyses, we employed RCS analysis to examine the dose-response relationship between the cardiovascular health indicators and dysglycemia (Figure. 3). The RCS findings indicate a generally inverse association between cardiovascular-health scores and dysglycemia (*P* for overall < 0.05), with evidence of nonlinearity confined to the health factor score in the NHANES overall SLD and MASLD groups (*P*_nonlinearity_ = 0.001).

**Figure 3.**
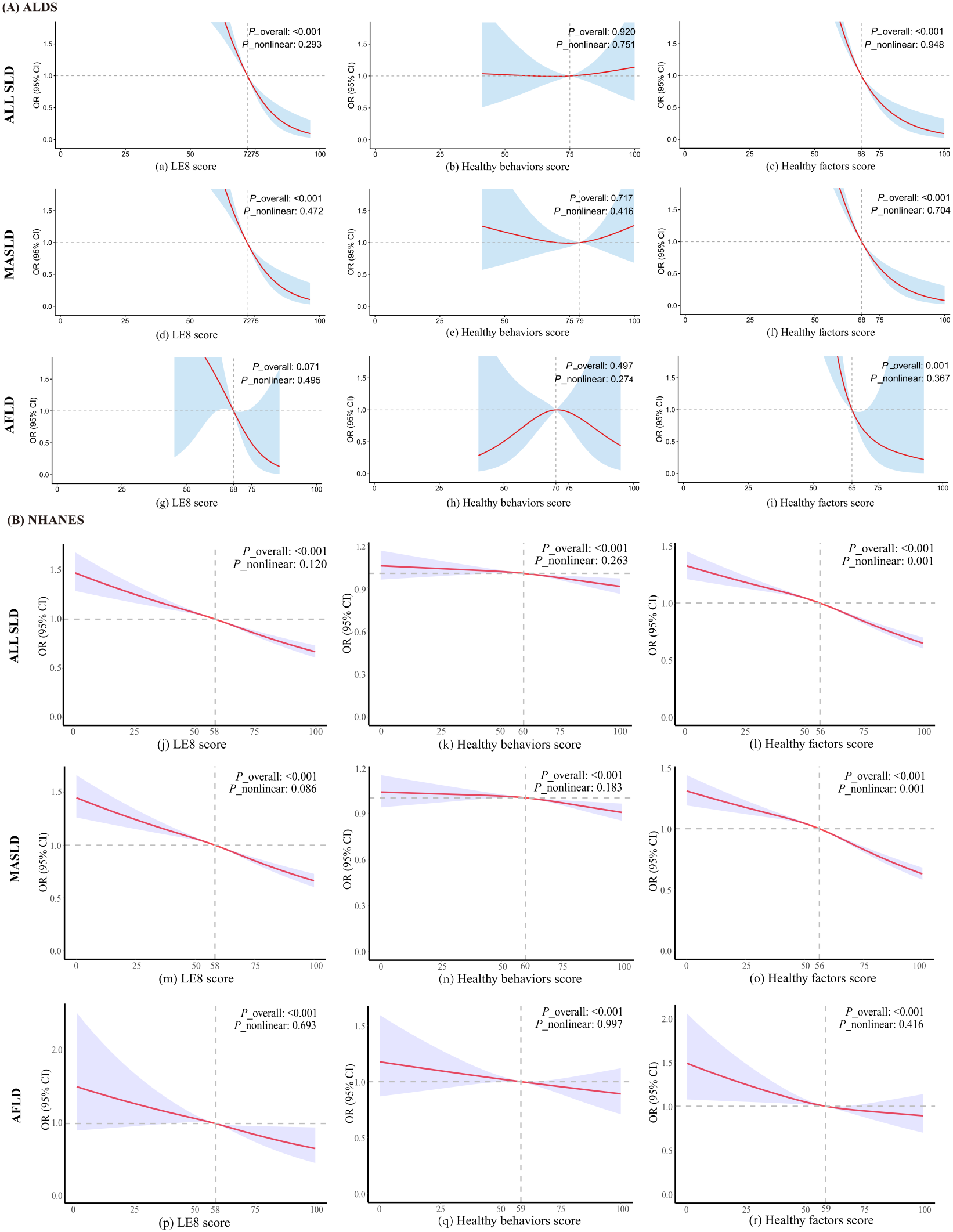
The dose–response relationship between cardiovascular health and dysglycemia across SLD groups in the ALDS and NHANES studies. **Abbreviations:** ALDS, Anhui Liver Disease Study; NHANES, National Health and Nutrition Examination Survey; SLD, steatotic liver disease; MASLD, metabolic dysfunction–associated steatotic liver disease; AFLD, alcoholic fatty liver disease; LE8, life’s essential 8; OR, odds ratio; 95% CI: 95% confidence interval. The ALDS has adjusted for age, gender, PIR, education level, and marital status; the NHANES has adjusted for age, gender, ethnicity, PIR, education level, and marital status.

### Association of cardiovascular health with all-cause mortality in individuals with dysglycemia and SLD

We further evaluated the association of cardiovascular health indicators with all-cause mortality among NHANES participants with concurrent dysglycemia and SLD subtypes (Table 2). Over a median follow-up of approximately 7.7 years, 355 deaths occurred among 3,191 individuals with SLD and dysglycemia. In the fully adjusted models, higher LE8 scores were significantly associated with a lower risk of all-cause mortality in the overall SLD population (HR = 0.98, 95% CI 0.96-0.99, *P* = 0.002). In the MASLD subgroup, the inverse association was stronger (HR = 0.97, 95% CI 0.95-0.99, *P* < 0.001). However, in the AFLD subgroup, higher LE8 scores were paradoxically associated with an increased risk of mortality (HR = 1.07, 95% CI 1.02-1.12, *P* = 0.003). The health factor score demonstrated a similar pattern: it was inversely associated with mortality in MASLD (HR = 0.99, 95% CI 0.97-1.00, *P* = 0.030) but positively associated with mortality in AFLD (HR = 1.09, 95% CI 1.05-1.13, *P* < 0.001). In contrast, the health behavior score was consistently associated with lower mortality risk in both MASLD (HR = 0.98, 95% CI 0.97-1.00, *P* = 0.011) and AFLD (HR = 0.98, 95% CI 0.95-1.00, *P* = 0.046), as well as in the overall SLD group (HR = 0.98, 95% CI 0.97-1.00, *P* = 0.005).

**Table 2.**
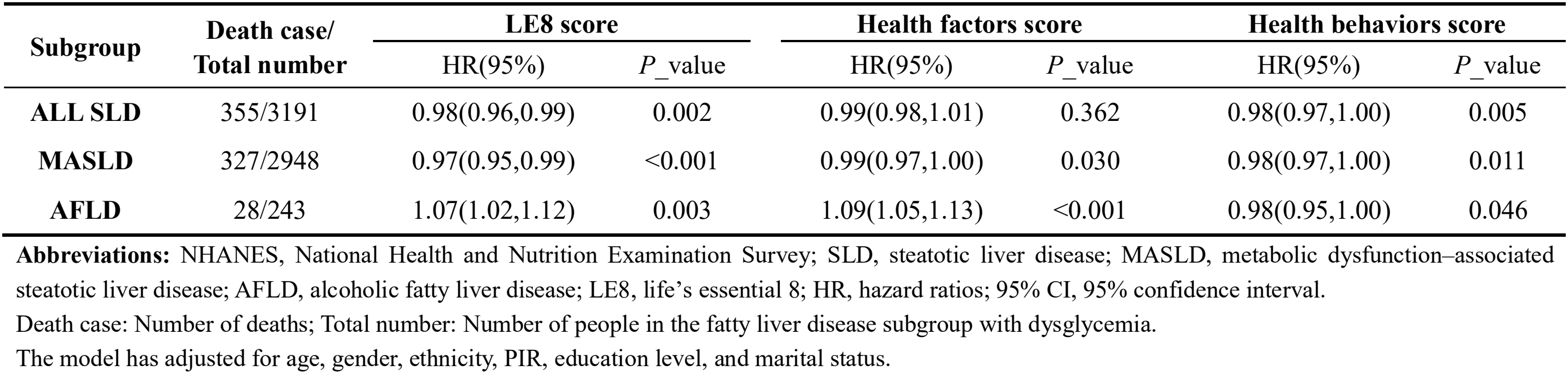
Association between all-cause mortality and cardiovascular health in patients with dysglycaemia and liver disease in NHANES.

### Subgroup analysis and sensitivity analysis

Subgroup analyses stratified by age and gender were conducted to examine the consistency of the primary findings (Supplementary material online, Table 6). In the ALDS study, the inverse association between LE8 and dysglycemia was more pronounced in participants aged ≥ 50 years (*P* for interaction = 0.041), while no significant interaction was observed by gender. In the NHANES study, no significant interactions were observed for either age or gender. When stratified by SLD subtype, no significant interactions were observed in most subgroups, except for age in the ALDS overall SLD population.

Sensitivity analyses were performed to assess the robustness of the results. First, when the outcome was restricted to diabetes (excluding prediabetes), the inverse associations of LE8 and health factor score with diabetes remained significant in both studies (Supplementary material online, Tables 7-8). Second, when the LE7 score (excluding the blood glucose component) was used as the exposure to avoid potential collinearity with the outcome definition, the associations were attenuated but remained statistically significant in most groups, except for AFLD in the ALDS cohort (Supplementary material online, Table 9).

## Discussion

Based on two independent cross-sectional studies, we found that among adults with SLD, CVH was significantly inversely associated with dysglycemia, and the direction of this association was consistent across SLD subtypes in both the Chinese and US populations. Specifically, the inverse association was more consistent in MASLD than in AFLD. In the US population, the relationship between CVH and all-cause mortality showed completely opposite directions in the MASLD and AFLD subgroups. Finally, in most analyses, health behavior scores were not significantly associated with dysglycemia.

Our finding that better cardiovascular health is associated with lower odds of dysglycemia in SLD patients is consistent with population-based evidence linking higher LE8 scores to more favorable cardiometabolic outcomes and lower mortality.^17^ The LE8 framework, which incorporates both health behaviors and health factors, provides a comprehensive assessment of cardiovascular health that extends beyond traditional risk factor evaluation.^9^ The strong inverse association between the health factor score and dysglycemia underscores the central role of metabolic health—including BMI, blood glucose, blood pressure, and lipid profile—in the pathogenesis of dysglycemia among SLD patients. This is biologically plausible, as these factors are directly involved in insulin resistance and glucose metabolism, which are core mechanisms linking SLD to diabetes.^7,8^ However, because blood glucose is included in LE8 and also contributes to the definition of dysglycemia, part of this association is structurally expected. The persistence of associations after removal of the glucose component in the LE7 sensitivity analysis supports the relevance of nonglycemic health factors, while the attenuated estimates underscore the need for cautious interpretation.^17,36^

In contrast, the health behavior score was not significantly associated with dysglycemia in most analyses. Given that dietary assessment in ALDS was based on percentile cut-offs, which loses information precision, and that sleep and physical activity were self-reported, substantial non-differential misclassification likely diluted true weak associations to statistical non-significance.^37,38^ Non-differential measurement error in nutritional epidemiology consistently biases relative risk estimates toward the null, and the attenuation is proportional to the magnitude of the measurement error.^37^ In addition, self-reported and objective measures of sleep and physical activity often show weak agreement and can predict metabolic outcomes in different directions, further complicating the interpretation of behavior-based scores derived from self-report instruments.^39^ Future studies should incorporate objective monitoring devices, such as accelerometers, to accurately capture behavioral exposures.^38^

The unexpected positive association between higher LE8 scores and all-cause mortality in the AFLD subgroup with dysglycemia warrants careful interpretation. Alcohol consumption is not explicitly included in the LE8 framework, and the score therefore does not capture this major etiological determinant. Higher or sustained alcohol exposure may also have contributed to residual risk and attenuated or masked the potential benefit associated with better CVH.^29,40,41^ However, this explanation alone is insufficient to account for the divergent directions observed between the health behavior and health factor scores in AFLD. In advanced alcohol-associated liver disease, BMI and blood pressure tend to decline as consequences of malnutrition, sarcopenia, and cirrhosis-related hemodynamic alterations, including portal hypertension and cirrhotic cardiomyopathy. Malnutrition is a common complication of alcohol-associated hepatitis that correlates directly with the degree of liver disease and mortality, and sarcopenia occurs in approximately 50% of patients with any degree of alcohol-related liver disease, conferring a two-fold risk of death.^42,43^ Patients with cirrhosis and portal hypertension exhibit characteristic hemodynamic changes with decreased systemic vascular resistance and low arterial blood pressure.^44^ Low BMI also independently increases mortality from alcohol-related diseases, and the harmful effect of alcohol consumption is substantially greater in persons with lower BMI.^45^ Because the LE8 scoring algorithm assigns higher sub-scores to BMI and blood pressure values closer to the “ideal” range, patients with more advanced disease may paradoxically receive higher health factor scores. This would create a spurious positive association between the health factor score and mortality that is driven by disease severity rather than by cardiovascular health. The weak protective signal retained by the health behavior score— likely reflecting the influence of smoking and physical activity—further supports the interpretation that the factor score is selectively biased in this population. In addition, the relatively small AFLD subgroup (n = 243 with dysglycemia, 28 deaths) may have produced unstable estimates. These findings should therefore be considered hypothesis-generating, and they argue against interpreting the LE8 total score or health factor score as a valid measure of CVH in AFLD without explicit adjustment for disease severity and nutritional status.

### Advantages and limitations

This study has several advantages. First, by simultaneously analyzing the association between CVH and dysglycemia in Chinese and US populations, it was possible to assess the consistency of the findings across different populations. Secondly, through the updated LE8 framework and LE7 sensitivity analysis, a comprehensive assessment of cardiovascular health was conducted, directly testing other associated factors apart from the glycemic component. Thirdly, the mortality data available in NHANES enabled researchers to explore the prognosis of patients with diabetes and SLD. It should be noted that there are several limitations. Firstly, the main analysis adopts a cross-sectional design, thus making it impossible to make causal inferences about the association between cardiovascular health and diabetes. Secondly, the methods for assessing hepatic steatosis in the two studies are different, which may lead to measurement heterogeneity. Thirdly, the dietary, physical activity, and alcohol consumption data in both studies are self-reported information, which may introduce recall bias and classification errors. Finally, although a series of covariates were adjusted for, residual confounding effects from unmeasured factors could not be excluded.

## Conclusions

In conclusion, this study provides important clinical and public health implications for the comprehensive management of patients with SLD: firstly, the management model for patients with SLD should be expanded from “solely focusing on the liver” to a tripartite comprehensive management framework of “cardiovascular - glucose metabolism - liver”; Secondly, physiological factors related to cardiovascular health (such as blood pressure, lipid levels, blood sugar, and weight control) have a more significant impact on patients’ long-term prognosis than behavioral indicators, suggesting that intervention strategies should prioritize optimizing metabolic indicators, followed by improving healthy behaviors; Finally, poor cardiovascular health may simultaneously drive glucose metabolism disorders and hepatic steatosis through common pathways such as chronic inflammation, insulin resistance, and oxidative stress, providing a new direction for the mechanism research of “diabetes and liver co-morbidity”.

## Acknowledgements

We thank all participants and staff from the ALDS and NHANES databases.

## Abbreviations

SLD: Steatotic liver disease
MASLD: Metabolic dysfunction–associated steatotic liver disease
AFLD: Alcohol-associated fatty liver disease
CVH: Cardiovascular health
AHA: American Heart Association
LE8: Life’s essential 8
BMI: Body mass index
ALDS: Anhui Liver Disease Study
NHANES: National Health and Nutrition Examination Survey
VCTE: Vibration-controlled transient elastography
CAP: Controlled attenuation parameter
FLI: Fatty liver index
TG: Triglycerides
GGT: γ-glutamyl transferase
CMRF: Cardiometabolic risk factor
PIR: Poverty income ratio
RCS: Restricted cubic spline
OR: Odds ratio
95% CI: 95% confidence interval
HR: Hazard ratio

## Author contributions

Jing Ni generated the idea for the study. Liongqiong Jiang and Junjie Xie contributed to the study design, interpretation, and drafting of the manuscript. Xinyuan Wang, Qianyun Wu, Wenwen Wang and Lingxiao Zhang performed the data analysis. Wanshui Yang and Jing Ni revised the manuscript critically for important intellectual content. All authors approved the final manuscript.

## Data availability

In the ALDS study, due to restrictions on patient privacy and the scope of informed consent, it was not possible to share any personal patient information with external researchers. However, proposals for collaborative research are welcome. If you need to obtain aggregated data, you can make a reasonable request via email to.

In the NHANES study, no data sets were generated or analyzed. Relevant data can be obtained from the NHANES database (https://www.cdc.gov/nchs/nhanes/index.htm).

